# Interpretable determinants of protein thermostability in protein design and foundation models

**DOI:** 10.64898/2026.12.11.773404

**Authors:** Mikhail A. Hameedi, Zachary A. Martinez, Lucas Schaus, Matt Thomson, Stephen L. Mayo

**Affiliations:** Department of Biology and Bioengineering, California Institute of Technology, Pasadena, CA, USA; Department of Chemistry and Chemical Engineering, California Institute of Technology, Pasadena, CA, USA; Alp Bio Inc., San Diego, CA, USA

## Abstract

Protein thermostability is determined by favourable and unfavourable structural and sequence interactions. Protein machine-learning models have demonstrably learned these thermostabilizing interactions, as they can generate stable proteins. Such interactions may be superimposed with other, unrelated protein concepts within the latent representations of these models and are hard to directly interpret. In this work, we show that protein design and foundation model latent representations are predictive of thermophilic adaptation. Sparse Autoencoders trained on these latent representations discover interpretable, established thermostability determinants. A dictionary assembled from these thermostability determinants is competitive with state-of-the-art supervised learning models at identifying stabilizing residues within protein structures and sequences. This represents a novel method for identifying known thermostability determinants within proteins.

## Introduction

Protein thermostability is a valuable property to optimize. Thermostable proteins are more robust to long-term storage (Polizzi *et al*., 2007), more tolerant of mutations and thus more evolvable in protein design and engineering campaigns (Bloom *et al*., 2006), more tolerant of the high temperatures in industrial reactions (Rigoldi *et al*., 2018; Atalah *et al*., 2019), and are often easier to crystallize for structural interrogation (Derewenda, 2010). Thermostability results from intertwined entropic and enthalpic contributions across residue-level, local-fold, global-fold and inter-protein scales (Szilágyi and Závodszky, 2000; Beadle and Shoichet, 2002; Berezovsky and Shakhnovich, 2005; Li, Zhou and Lu, 2005; Coleman and Sharp, 2010; Yoshida *et al*., 2021). Testing per-residue contributions to thermostability is also difficult. Methods that measure thermostability are either medium-throughput like differential scanning fluorimetry (Niesen, Berglund and Vedadi, 2007), or are high-throughput but rely on a proxy for thermostability, like cDNA display proteolysis (Tsuboyama *et al*., 2023). Thermostability data is therefore scarce, and so intractable for machine-learning (ML). Identifying starting points for mutagenesis to improve protein thermostability is consequently an active area of research.

ML models trained on one data type can develop internal representations that encode a different, correlated property. For example, ESM2, a protein language model (PLM) trained on millions of protein sequences in the UniRef50 database (Lin *et al*., 2023), has transformer attentions that correlate to structural contacts within the protein. ESM2 therefore had emergently learned the biophysical property of protein structure by training exclusively on protein sequences. Thermostability derives from both sequence and structural determinants. Both sequence and structural data are more plentiful than thermostability data and have been used to train PLMs like ESM2 as well as protein design models like the inverse folding models ProteinMPNN (Dauparas *et al*., 2022), LigandMPNN (Dauparas *et al*., 2025), ESM-IF1 (Hsu *et al*., 2022), absolute folding free energy (Δ*G*) prediction models like RINAMI (Tomita and Chikenji, 2026), and foundation models like SaProt (Su *et al*., 2023). During training, these models modelled structural data, sequence data, ligand data and even ΔG data. They therefore may have learned the determinants of protein thermostability. ProteinMPNN in particular has been shown to generate protein sequences whose proteins have higher thermostability than the input protein structure (Sumida *et al*., 2024). The protein representations produced by these models are polysemantic, they store more concepts (thermostability, domain identity, active site residues, etc.), than the representations have dimensions (Scherlis *et al*., 2025). This makes their representations difficult for humans to interpret.

Recently, Sparse Autoencoders (SAEs), have emerged as a tool to investigate the high-dimensional embeddings of large language models (LLMs). SAEs take the dense, polysemantic features in LLM embeddings and reduce their polysemanticity (Cunningham *et al*., 2023; Gao *et al*., 2025), by projecting the input representation space into a higher dimensional latent space using a sparsity penalty (Rajamanoharan *et al*., 2024). This facilitates a human-interpretable understanding of what language semantics are encoded in the high-dimensional embeddings of these LLMs (Radford, Jozefowicz and Sutskever, 2017). For example, if dimension 3 of the representations contains superimposed information about language identity and geographical place names, an SAE should ideally disentangle these into 2 distinct, interpretable features in its sparse feature representation space. SAEs have been applied to PLMs, such as ESM2 (Gujral *et al*., 2025; Simon and Zou, 2025; Murakami, Hashidate and Matsunaga, 2026), to reveal how information on structure and function is encoded in ESM2 sequence embeddings, as well as to structural embeddings produced by the message passing neural network (MPNN), of ProteinMPNN’s structural encoder (Mukkavilli *et al*., 2026). There are additional promising embeddings such as the structural embeddings produced by the GVP (Geometric Vector Perceptron)-GNN-Transformer of ESM-IF1’s structural encoder (Jing *et al*., 2021), and the joint sequence-structural embeddings such as those produced by SaProt or RINAMI. These novel applications of SAEs may reveal how these embeddings encode thermostability and so assist in finding residue starting points for design campaigns to optimize thermostability.

In this work, we show that the intrinsic property of thermostability is contained in structure-based, sequence-based and joint sequence-structure embeddings to varying degrees of interpretability on the dimensional level. Subsequently, SAEs were trained to interrogate residue-level embeddings of these models. These SAEs find residue, secondary-structure and global determinants of thermostability. A dictionary of SAE sparse features across models was built by feature activation correlation to known thermostability propensities. This dictionary found known starting points for mutagenesis in experimental datasets. Combined, this reveals that learned embeddings across models contain interpretable and hierarchical determinants of thermostability, despite varying training objectives. These identified thermostability determinants can be applied productively to known experimental datasets.

## Materials and Methods

### Dataset assembly and curation

Protein sequence-structure pairs were acquired from CATH structure depositions (Orengo *et al*., 1999), within ProteinMPNN’s training and validation sets – approx. 156,000 structures. The organism of origin for each protein structure was identified using PDB accession information (Yu *et al*., 2015). PDB structures from thermophiles were identified by searching for heat-related etymologies such as ‘therm,’ or ‘cald,’ in organism names as well as for known thermophilic organisms. The resulting list of thermophilic organisms was subsequently checked against optimum growth temperatures of said organisms using the BacDive database (Schober *et al*., 2024) to ensure that each organism had an optimum growth temperature above 45 °C. The UniProt accession codes (Bateman et al., 2024), for these assembled thermophile structures were used to identify which protein family each structure came from. The remainder of the dataset was searched for non-thermophile proteins from the same Uniprot protein families. For each protein family-matched thermophile/non-thermophile pair, TMalign was used to find and keep the top structural alignment. Any sequence with 100% sequence identity to another sequence in the family- and fold-matched dataset was discarded. This left us with 2,154 thermophile and 2,154 non-thermophile proteins. MMSeqs2 (Steinegger and Söding, 2017), was used to cluster sequences by 30% sequence identity using 80% bidirectional coverage, and greedy-set-cover clustering. This produced 2,884 clusters. These sequence/structure clusters were subsequently randomly split 80/20 into training and test sets. Consequently, the train and test sets contain little to no sequence homology.

### Computing embeddings across different models

The family- and fold-matched protein sequences and structures had their multi-chain embeddings computed using 8 models. (1) One-hot embeddings (Lin, May and Taylor, 2002). (2) Physicochemical embeddings using Georgiev descriptors (Georgiev, 2009). (3) Protein backbone structural embeddings using the full ProteinMPNN backbone structural encoder. (4) Protein backbone structural embeddings with (LigandMPNN_SC) and without (LigandMPNN) ligand-sidechain context, using the successive protein backbone and protein-ligand structural encoders of LigandMPNN. (5) Protein backbone structural embeddings using the full structural encoder of ESM-IF1 as well as only the GVP-GNN portion of this encoder. (6) Sequence embeddings using the 3 billion (3B – used only in classification), 650 million (650M) and 35 million (35M), parameter ESM2 models. (7) Sequence/structure embeddings using the final ESM/BERT layer of SaProt (Wolf *et al*., 2020). (8) Sequence/structure embeddings using RINAMI’s final cross-attention layer prior to the Δ*G* prediction head. For the learned embeddings, pretrained model weights were used. All embeddings were saved as per-residue .npz numpy arrays for classification and labelled with a 1 or 0 in their filenames depending on whether the original protein came from a thermophile or non-thermophile respectively.

### Classification and statistical analysis

Per-protein embeddings were taken and mean-pooled to make them all the same length. 5-fold cluster-based cross-validation classification was performed on an ensemble of 5 classifiers. This ensemble included an XGBoost boosted trees classifier, a random forest (RF) classifier, a multilayer perceptron (MLP) classifier, a logistic regression (LR) classifier and a Support Vector Machine with Radial Basis Functions (SVM-RBF) classifier. Several statistics were calculated for the trained model. Namely accuracy, precision, f1, recall and receiver operating characteristic area under curve (ROC AUC) (Pedregosa *et al*., 2011; Chen and Guestrin, 2016). To determine dimensional importance across embeddings, the Shap package was used for Shapley analysis on each dimension of the test set protein embeddings during classification by XGBoost, LR and RF (Lundberg, Allen and Lee, 2017). This was excluded from SVM-RBF and MLP classification owing to the high dimensionality of input embeddings and the absence of dedicated, computationally light packages for these 2 classifiers. Furthermore, per-dimension ablation (in which the value of that mean-pooled dimension was set to 0), and permutation (in which the value of that mean-pooled dimension is shuffled with the value for the same dimension from another test set protein), was performed on the pre-trained classifiers and the change in ROC AUC and accuracy was measured. Each dimension was ranked by how often it ranked in the top 10 across the classifiers in the ensemble for its Shapley value, permutation change in accuracy, permutation change in ROC AUC, ablation change in accuracy and ablation change in ROC AUC. Dimensions from directly interpretable embeddings (one-hot and Georgiev), were interpreted at this point.

### Correlations between dimensions and protein sequence and structural features

Spearman’s rank correlation coefficients (ρ) were computed between mean dimension values and continuous variables for sequence-derived and structure-derived biophysical properties of proteins for the full dataset. Namely, the thermophile label, average contact separation, mean solvent-accessible surface area (SASA) per residue, chain length, number of contacts (where contacts between Cαs are defined as at least 4 residues apart and within 8 Å of one-another), contact density (the number of contacts divided by the number of residues), radius of gyration (The root-mean-square distance of every Cα atom from the structure’s centroid), number of residues, fraction of long range (>24 Å) contacts, normalized and raw algebraic connectivity (the second smallest eigenvalue of the input graph’s Laplacian matrix), total SASA, percentage ß-strand, percentage loop, percentage helix, relative contact order (average contact separation divided by chain length), number of chains, proline fraction, charged fraction, lysine to arginine ratio, aromatic fraction, hydrophobic fraction, grand average hydropathy, aliphatic index, isoelectric point, log_10_(sequence length), sequence length, cysteine fraction, glycine fraction, polar fraction, [I,V,Y,W,R,E,L] fraction, combined asparagine and glutamine fraction, acidic residue fraction, basic residue fraction, molecular weight, instability index (Guruprasad, Reddy and Pandit, 1990), predicted helix fraction, predicted turn fraction and predicted ß-sheet fraction.

### SAE data and training

The clusters of proteins used in training the classifiers were split 80/20 into training and validation sets for SAE training. SAE training set clusters of proteins for ProteinMPNN, ESM-IF1, ESM-IF1 GVP-only, SaProt, ESM2 650M, ESM2 35M, LigandMPNN and LigandMPNN_SC contained >2,750 proteins and >1,000,000 per residue embeddings. RINAMI does not compute embeddings on proteins >1,000 residues and so has fewer (1,929), proteins and 759,091 per residue embeddings in its SAE training set. Proteins longer than 500 residues were randomly subsampled down to 500 to prevent domination of training by very large proteins. Subsampling was performed once at the start of training. The same was done for the validation set proteins. A TopK SAE was selected owing to its successful prior deployment in (Gujral *et al*., 2025). For each model shown in Table 1, an SAE was trained on per-residue embeddings. Hyperparameters were tuned using an exhaustive grid search over selected parameters. The hyperparameters tuned during training included: Expansion factor (the dimensional expansion of the sparse layer vs. the input layer), K (the number of active features per residue), aux_k (the dead-feature revival budget – where a dead feature is a feature that fails to activate in two consecutive training steps), learning rate, learning rate scheduling, batch size and seed number. Training loss was computed through MSE loss. The number of dead features was tracked throughout training. Best SAE hyperparameters were selected using a Pareto frontier between mean validation/train MSE loss gap (as a percentage at epoch 100), over 3 seeds and dead-feature percentage. Dead features were defined as features whose exponential moving average of activation frequency through training drops below 0.01% of residues. These two metrics were chosen to optimize overfitting and dead features simultaneously. The chosen hyperparameters are shown in Table 1. Training curves are displayed in Supplementary Figure 1.

**Table 1.** Selected SAE hyperparameters.

| **Model** | **Input dimension** | **Hidden dimension** | **Expansion** | **K** | **AuxK** | **Learning rate** | **Learning rate mode** | **Batch size** | **Validation/Train MSE loss gap (%)** | **Dead features** | **Specificity (% nonzero)** | **R<sup>2</sup> (%)** |
|---|---|---|---|---|---|---|---|---|---|---|---|---|
| ProteinMPNN | 128 | 1024 | 8 | 32 | 128 | 0.0002 | scheduled | 512 | -0.29 | 16 | 3.13 | 92 |
| LigandMPNN | 128 | 512 | 4 | 32 | 64 | 0.002 | scheduled | 4096 | 0.55 | 0 | 6.25 | 90 |
| LigandMPNN_SC | 128 | 512 | 4 | 32 | 32 | 0.002 | scheduled | 4096 | 0.61 | 0 | 6.25 | 90 |
| RINAMI | 128 | 1024 | 8 | 32 | 64 | 0.0002 | scheduled | 1024 | -0.69 | 12 | 3.13 | 97 |
| ESMIF1 | 512 | 1024 | 2 | 32 | 32 | 0.0002 | scheduled | 2048 | 1.66 | 0 | 3.13 | 75 |
| ESMIF1GVP | 1792 | 3584 | 2 | 32 | 224 | 0.0002 | scheduled | 512 | 3.78 | 1 | 0.89 | 76 |
| SaProt | 1280 | 2560 | 2 | 32 | 64 | 0.002 | constant | 2048 | 1.86 | 39 | 1.25 | 73 |
| ESM2-650M | 1280 | 2560 | 2 | 8 | 224 | 0.002 | constant | 2048 | 4.34 | 60 | 0.31 | 50 |
| ESM2-35M | 480 | 960 | 2 | 8 | 16 | 0.00002 | scheduled | 2048 | 2.74 | 1 | 0.83 | 55 |

### SAE dimensional decomposition and analysis

Dimensions of interest identified by the classification ensembles were reconstructed by a weighted sum across all SAE features. To assess how well each dimension was reconstructed, the per-protein reconstructed mean dimension value was compared against the per-protein true mean dimension value, and Spearman’s ρ computed between these two. Each SAE feature’s contribution to each dimension was calculated as ā × *W_dec_*[*i*, *j*], where ā is sparse feature *i*’s mean activation magnitude across all residues and *W_dec_*[*i*, *j*] is the signed value of feature *i*’s projection along dimension *j* in the decoder weight matrix. Amino acid residue enrichment for that feature was calculated using log 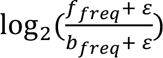, where *f_freq_* is the fraction of firing residues for a feature that are a specific amino acid, *b_freq_* is the fraction of all non-firing residues that are a specific amino acid and + *ε* is a small (1e-4), pseudocount to avoid log_2_(0), and divisions by 0. Next, the preferred secondary structure background of firing residues was calculated using 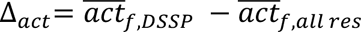 where 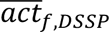 is the mean activation for feature *f* in a specific Defined Secondary Structure of Proteins (DSSP)-identified secondary structure background and 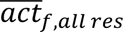 is the mean activation of feature *f* across all residues (Kabsch and Sander, 1983). All of these were computed for the test-set proteins, and each protein structure was ranked by mean and net activation for said features. The per-residue activations were written to replace the per-residue B-factors in the structure PDB files. These activations were subsequently visualized for the top structures by mean feature activation values using PyMol in order to visualize where activation was occurring in the structures.

### SAE feature dictionary construction

Motifs known to either stabilize or destabilize a protein were identified, residue populations of interest for each motif were extracted, and a continuous variable found to describe the stabilizing or destabilizing effect of each motif (Table 2). Spearman’s ρ was subsequently calculated between each motif’s continuous variable and the activation magnitude of features that fired in that motif’s population, followed by Benjamini-Hochberg FDR correction. A heatmap was constructed of the strongest correlations across models. These SAE features were visualised on PyMol structures as described above to confirm their validity. For those motifs which were not found using the correlation methodology above, a rubric was constructed according to a set of tests that a feature had to pass to be considered as representing a particular motif (Table 3). A heatmap was constructed plotting the fraction of tests passed by the top features for each motif. These SAE features were visualised in PyMol as described above to confirm their validity. All SAE features were combined to produce a final dictionary of SAE features for stabilizing and destabilizing protein motifs.

**Table 2.** Stabilizing/destabilizing motifs and their continuous variables.

| **Feature** | **Motif** | **Population** | **Continuous variable** | **Citation** |
|---|---|---|---|---|
| **S1** | Hydrophobic packing | Hydrophobic residues | Eisenberg & McLachlan Atomic solvation energy | (Eisenberg and McLachlan, 1986) |
| **D1** | Exposed hydrophobics | Hydrophobic residues | Eisenberg & McLachlan Atomic solvation energy | (Eisenberg and McLachlan, 1986) |
| **S2** | Salt bridges | All charged residues | Barlow & Thornton salt-bridge geometry, count | (Barlow and Thornton, 1983) |
| **D2** | Unsatisfied charges | All charged residues | Unpaired and buried charged residue counts |  |
| **S3** | Cysteine covalent bonds | All C residues | Labelled S-S bonds and known S-S geometry |  |
| **S4** | Rigid loops | Non-cryo-EM loop residues | Per-protein Z-scored, normalized Cα B-factor |  |
| **D3** | Flexible loops | Non-cryo-EM loop residues | Per-protein Z-scored, normalized Cα B-factor |  |
| **S5** | Prolines in loops | Loop residues | −1 Pro, 0 other counts |  |
| **D4** | Glycines in loops | Loop residues | +1 Gly, 0 other counts |  |
| **S6a** | Stabilizing N-caps | N-cap residues | Doig & Baldwin N-terminal helix ΔG | (Doig and Baldwin, 1995) |
| **D5a** | Destabilizing N-caps | N-cap residues | Doig & Baldwin N-terminal helix ΔG | (Doig and Baldwin, 1995) |
| **S6b** | Stabilizing C-caps | C-cap residues | Doig & Baldwin C-terminal helix ΔG | (Doig and Baldwin, 1995) |
| **D5b** | Destabilizing C-caps | C-cap residues | Doig & Baldwin C-terminal helix ΔG | (Doig and Baldwin, 1995) |
| **S7** | Short contact separation | All residues | Mean Cα-Cα contact sequence separation |  |
| **D6** | Long contact separation | All residues | Mean Cα-Cα contact sequence separation |  |
| **S8a** | High helix propensity | Helix residues | Pace & Scholtz helix propensity | (Pace and Scholtz, 1998) |
| **D7a** | Low helix propensity | Helix residues | Pace & Scholtz helix propensity | (Pace and Scholtz, 1998) |
| **S8b** | High strand propensity | Strand residues | Street & Mayo normalized strand propensity | (Street and Mayo, 1999) |
| **D7b** | Low strand propensity | Strand residues | Street & Mayo normalized strand propensity | (Street and Mayo, 1999) |

**Table 3.** Stabilizing/destabilizing motifs and their rubric tests.

| **Feature** | **Motif** | **AA test** | **SS test** | **Key discriminators** |
|---|---|---|---|---|
| **S6b** | Stabilizing C-caps | Y,Q,E,R,M,H,L,K | Non-helix | Must fire at helix C-cap position |
| **D1** | Exposed hydrophobics | F,I,L,M,V,W,Y | Loops | High SASA firing and hydrophilic contacts |
| **D2** | Unsatisfied charges | K,D,R,E,H | No preference | Buried repulsive/hydrophobic contacts and exposed, repulsive contacts |
| **D5b** | Destabilizing C-caps | N,G,C,D,S,V | Non-helix | Must fire at helix C-cap position |

### SAE dictionary application to GB1 and CD4 D1-D2

PDB structures of the B1 immunoglobulin-binding domain of streptococcal protein G (GB1) (PDB_ID: 1PGA), and the D1-D2 domains of human cell surface glycoprotein CD4 bound to HIV GP120 (PDB_ID: 1GC1) were downloaded (Gallagher *et al*., 1994; Kwong *et al*., 1998). Neither structure is found in our 4308-structure dataset and MMSeqs2 produced no significant match in the assembled dataset at any coverage. The D1-D2 domains of CD4 were saved as a separate .pdb structure to apply just this protein to our SAE dictionary. Per-residue GB1 and D1-D2 embeddings were computed using all the aforementioned protein design and foundation models. These per-residue embeddings were passed through each pretrained SAE that produced features identified in our assembled SAE feature dictionary. Each feature in the dictionary was visualised on GB1 and D1-D2 using PyMol. For D1-D2, residues with feature activation magnitudes greater than 0 were collected and cross-referenced against the residues mutated in (Bahn-Suh *et al*., 2026) to improve thermostability of the construct. For GB1, the chemical denaturation dataset collected by (Nisthal *et al*., 2019), was acquired as a generous gift from Protabit LLC. Wild-type (WT) experimental chemical denaturation midpoint (C_m_) and denaturation susceptibility, m-, values were obtained from (Myers *et al*., 1995; O’Neil *et al*., 1995). A ΔΔ*G* value was calculated for every mutant in the experimental dataset. Mean ΔΔ*G* values were calculated at every position in the protein at which site-saturation mutagenesis was performed (55/56 positions). A WT residue was denoted stabilizing if the mean ΔΔ*G* value was destabilizing and vice versa. In our SAE feature dictionary, a position was defined as stabilizing if it was identified by a stabilizing motif in the dictionary and destabilizing if it was identified by a destabilizing motif in the dictionary. Any position that was not returned by the SAE dictionary or that was identified by an equal number of stabilizing and destabilizing motifs in the dictionary was defined as null (‘N’). RINAMI and ThermoMPNN (Dieckhaus *et al*., 2024) were used to predict mean ΔΔ*G* values at each position in GB1. These predicted values were used to designate each WT position as stabilizing or destabilizing. A 10,000-replicate random stabilizing/destabilizing designation control across 55 experimentally tested residues was used as a random baseline. For positions returned as a stabilizing or destabilizing position by the SAE, predictive accuracy was assessed across all 3 models (SAE, RINAMI and ThermoMPNN) as well as the random baseline. Mean experimental ΔΔ*G* values were calculated for positions returned as stabilizing, destabilizing or ‘N,’ by the SAE. During comparison, E15 was excluded because it was produced by sparse features found within RINAMI embeddings in our SAE dictionary.

## Results

### Embeddings contain signal predictive of thermostable protein adaptations

The labelled, family- and fold-matched dataset of 4,308 protein structures produced embeddings that accurately predicted whether a protein came from a thermophile or non-thermophile across a range of classifiers. Learned embeddings as well as one-hot and Georgiev embeddings were clustered by sequence identity and split into classifier training and test sets across 5-folds. These were used to train and test an ensemble of classifiers (Figure 1a). PLM embeddings performed the best. ESM2 3B embeddings lead in ROC AUC (93%), Accuracy (85%), Precision (86%), Recall (85%), and F1 (85%) (Figure 1b). These are interspersed with ESM2 650M embeddings and SaProt embeddings and closely followed by ESM2 35M embeddings. Following these embeddings are the Georgiev, one-hot and RINAMI embeddings with all metrics between 70% and 80%. Finally, the purely structural models performed the worst. ESMIF1 and ESMIF1 GVP had metrics between 60% and 75%, and ProteinMPNN, LigandMPNN and LigandMPNN-SC had metrics ranging between 55% and 65% (Supplementary Table 1). Combined, this shows that sequence-conditioned models are the most predictive for mean-pooled embeddings of whether a protein came from a thermophilic organism, followed by models conditioned on both sequence and structure, one-hot embeddings, Georgiev embeddings and finally the structure-conditioned models. Because thermophilic organisms have proteins adapted to fold and function at higher temperatures, this suggests that these models have learned some determinants of thermostability, a task that none of these models were trained to perform.

**Figure 1:**
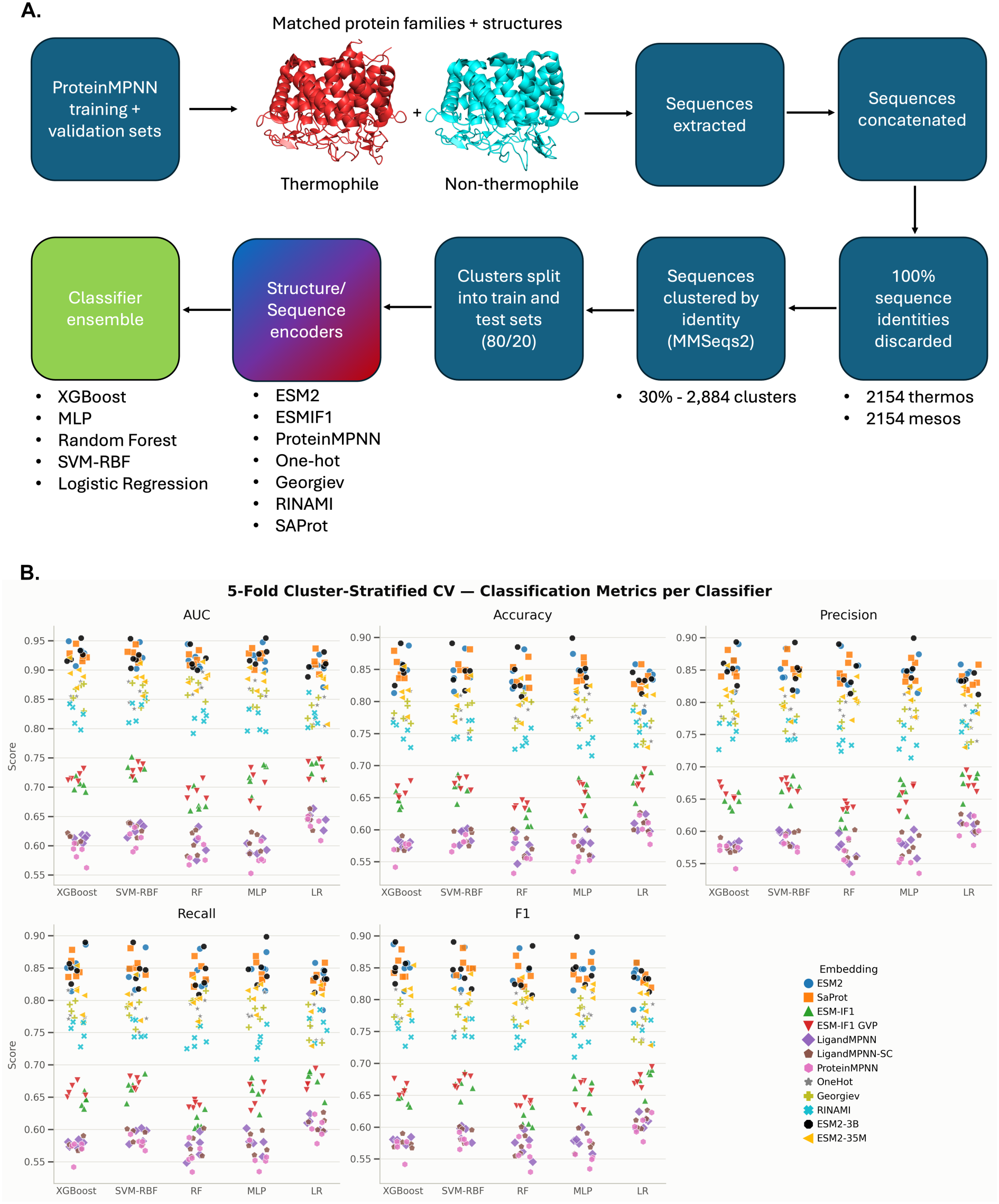
Classification pipeline and results. **A.** A dataset of structure- and family-matched proteins from thermophiles (PDB_ID: 3WKF), and non-thermophiles (PDB_ID: 3VW5) (Fujiwara *et al*., 2013, 2014), was assembled from the training- and validation-set of ProteinMPNN. Any sequence with 100% identity to any other in the dataset was discarded to avoid train-test leakage. Remaining sequences were clustered by 30% sequence identity, split 80/20 into training and test clusters, before being fed into pre-trained protein design and foundation models. Embeddings were computed from these models. One-hot and Georgiev embeddings were also produced. All embeddings were subsequently classified using a classifier ensemble of XGBoost, SVM-RBF, RF, MLP and LR. **B.** K-fold classification results across each tested model and metric using each classifier. Each datapoint for each model represents one of 5 folds tested for reproducibility. Each metric is a labelled sub-chart in the overall figure.

### Embeddings with strong predictive performance have an interpretable relationship with biophysical thermostability determinants

ESM2 35M embeddings have strong predictive performance for thermophile adaptation (mean accuracy = 81%, mean ROC AUC = 89%), and the dimension leveraged the most during classification encodes an interpretable relationship with established thermostability determinants. Important classification dimensions were found by scoring each dimension’s permutation- and ablation-based change in accuracy and ROC AUC across all 5 classifiers, plus Shapley values across 3 classifiers (23 metrics total). Spearman’s ρ values were computed between known structure- and sequence-based thermostability determinants and mean-pooled dimension values. The trained SAE was then used to reconstruct identified important dimensions. Amino-acid and secondary-structure preferences for top features were then mapped onto structures for interpretation. ESM2 dimension 20 (D20), scored in the top 10 in 15/23 classification metrics (Table 4), and had a moderate negative correlation (ρ = -0.51), with the fraction of isoleucine, valine, tyrosine, tryptophan, arginine, glutamate and leucine residues in the protein, [I,V,Y,W,R,E,L] fraction. ESM2 35M dimension 20 had a sparse feature reconstruction of ρ = +0.79 (Figure 2a), by the SAE. During reconstruction, feature 753 (f753) contributed the largest decrease in D20 value and f413 contributed the largest increase in D20 value (Figure 2b). F753 and f413 have a +12.88 and +3.65 log_2_ fold-change for firing in arginines and methionines respectively. F753 is biased towards α-helices while f413 is biased towards unstructured loops. F753 fires on arginine residues (Figure 2c), in helices (Figure 2d), f753-firing arginines are solvent exposed (Figure 2e), and have high helix propensity. Both solvent interactions and helix formation stabilize the protein. F753-firing on arginines specifically, decreases the value of dimension 20 and increases the [I,V,Y,W,R,E,L] fraction of which arginine is a member. Conversely, f413 fires on methionine residues in loops. Hydrophobic residues firing in solvent exposed loops (Figure 2f) are destabilizing. F413-firing on methionines specifically, increases the value of dimension 20 and decreases the [I,V,Y,W,R,E,L] fraction of the protein. Combined, this establishes an interpretable relationship between residue-level thermostability determinants and the global thermostability property of [I,V,Y,W,R,E,L] fraction. This illustrates one mechanism by which ESM2-35M’s predictive signal can be grounded in known thermostability biophysics.

**Figure 2.**
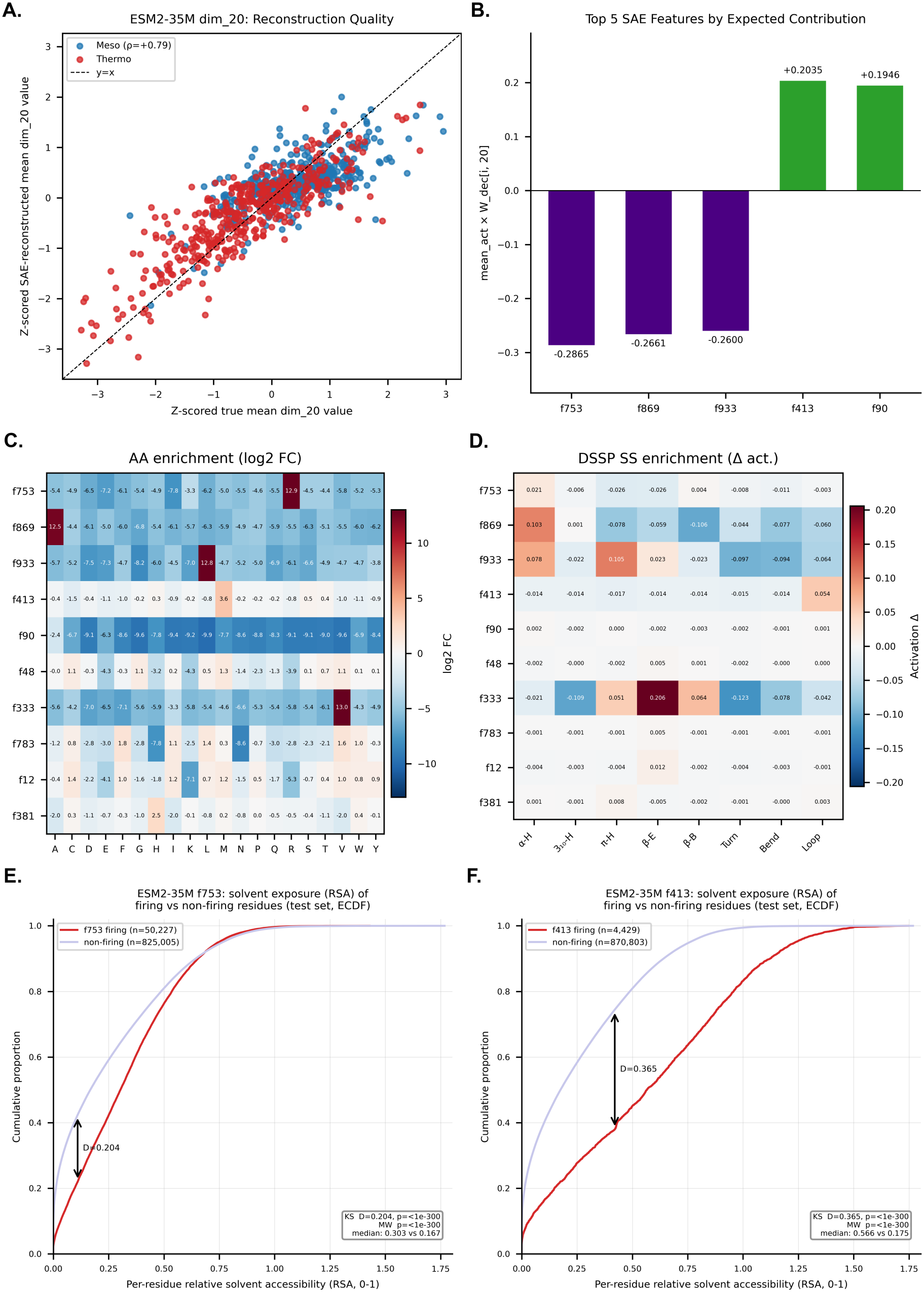
SAE reconstruction of classifier dimensions. **A.** Dimensional reconstruction by the SAE. Each datapoint represents a protein in the test set of embeddings. Data are coloured depending on whether they came from a thermophile (red), or a non-thermophile (blue). The line y = x is displayed and the true and reconstructed mean D20 values are displayed for each protein. **B.** Graph showing expected contribution of the top 5 features identified by the SAE to ESM2 35M D20, along with whether it increases (green) or decreases (purple) mean D20 value. This was computed on test set proteins. **C.** How often any of the 20 amino acids appear in residues where top contributing ESM2 35M D20 features fire. The log_2_ fold-change compared to all non-firing residues is listed and coloured in red for increased and in blue for decreased. **D.** ESM2 35M D20 secondary structure feature enrichment heatmap. Values in boxes are mean activation strength in each DSSP secondary structure background minus overall mean activation for a given feature. Red shows a feature has stronger activation in a specific secondary structure than its overall mean activation and blue shows a feature has weaker activation in a specific secondary structure than its overall mean activation. **E.** ECDF for ESM2 35M f753 solvent exposure. Per-residue relative solvent accessible area (RSA) amongst f753-firing residues (red curve), in the test set are plotted in contrast to non-f753-firing residues (pale blue curve). Median RSA values are printed in the legend, and Kolmogorov-Smirnov D-, and p-values are printed in the header. **F.** ECDF for ESM2 35M f413 solvent exposure.

**Table 4.** Important classification dimensions for learned embeddings.

| **Model** | **Dimension** | **Top 10 metrics** | **Best property** | **Best ρ** |
|---|---|---|---|---|
| ProteinMPNN | 17 | 22 | pct_loop | 0.71 |
| LigandMPNN | 37 | 21 | mol_weight | 0.52 |
| RINAMI | 120 | 19 | arg_lys_ratio | -0.54 |
| LigandMPNN-SC | 37 | 18 | mol_weight | 0.52 |
| ProteinMPNN | 14 | 17 | aliphatic_idx | 0.34 |
| ESM-IF1 | 3 | 16 | mol_weight | 0.31 |
| LigandMPNN-SC | 115 | 16 | radius_of_gyration_A | 0.25 |
| LigandMPNN | 115 | 15 | radius_of_gyration_A | 0.25 |
| ProteinMPNN | 76 | 15 | n_contacts | -0.51 |
| ESM2-35M | 20 | 15 | ivywrel_frac | -0.52 |

**Table 5.** Sparse feature dictionary of stabilizing and destabilizing motifs.

| **Motif** | **Motif description** | **Model** | **Feature** |
|---|---|---|---|
| **S1** | Hydrophobic packing | ProteinMPNN | F849 |
| **D1** | Exposed hydrophobics | RINAMI/SAProt | F945/F616 |
| **S2** | Salt bridges | SAProt | F2497 |
| **D2** | Unsatisfied charges | ProteinMPNN | F600 |
| **S3** | Cysteine covalent bonds | SAProt | F2068 |
| **S4** | Rigid loops | ESM2 35M | F696 |
| **D3** | Flexible loops | ESMIF1 | F49 |
| **S5** | Prolines in loops | LigandMPNN | F491 |
| **D4** | Glycines in loops | ESM2 35M | F751 |
| **S6a** | Stabilizing N-caps | ESM2 35M | F242 |
| **D5a** | Destabilizing N-caps | ESMIF1 | F855 |
| **S6b** | Stabilizing C-caps | ESM2 35M | F401 |
| **D5b** | Destabilizing C-caps | ESM2 35M | F763 |
| **S7** | Short contact separation | ESM2 35M | F648 |
| **D6** | Long contact separation | ESMIF1GVP | F848 |
| **S8a** | High helix propensity | ESM2 35M | F869 |
| **D7a** | Low helix propensity | ProteinMPNN | F471 |
| **S8b** | High strand propensity | ESM2 35M/650M | F561/F2502 |
| **D7b** | Low strand propensity | ESMIF1GVP | F47 |

### Construction of a cross-model SAE feature thermostability dictionary

Sparse features from all trained SAEs found known protein stabilizing and destabilizing motifs. Spearman’s ρ values were computed between established protein design continuous variables and sparse feature activation magnitudes. This produced a heatmap of correlations between sparse features from each model and the protein design variable (Figure 3a). The sparse features with the most positive correlations with each motif were identified and visualised in structures to assess whether it did capture the motif. For example, SaProt F2068 successfully identifies disulfide bridges (Figure 3b). The majority (15/19) of the 19 motifs were successfully identified within the sparse features produced by the SAEs. However, sparse features for stabilizing C-terminal helix caps, solvent-exposed hydrophobic residues, unsatisfied and repulsive charges and destabilizing C-terminal helix caps remained elusive. Visual inspection of the highest correlating features did not capture the expected motifs. A rubric was used to find these features specifically. The sparse features that passed all rubric tests were then visualised on structures to confirm that they captured the motifs in question. For example, RINAMI f945 and SaProt f616 find exposed hydrophobic residues (Supplementary Figure 2). This successfully identified the remaining motifs. Combined these two methodologies allowed assembly of a dictionary of sparse features that captured known stabilizing and destabilizing protein motifs (Table 6).

**Figure 3.**
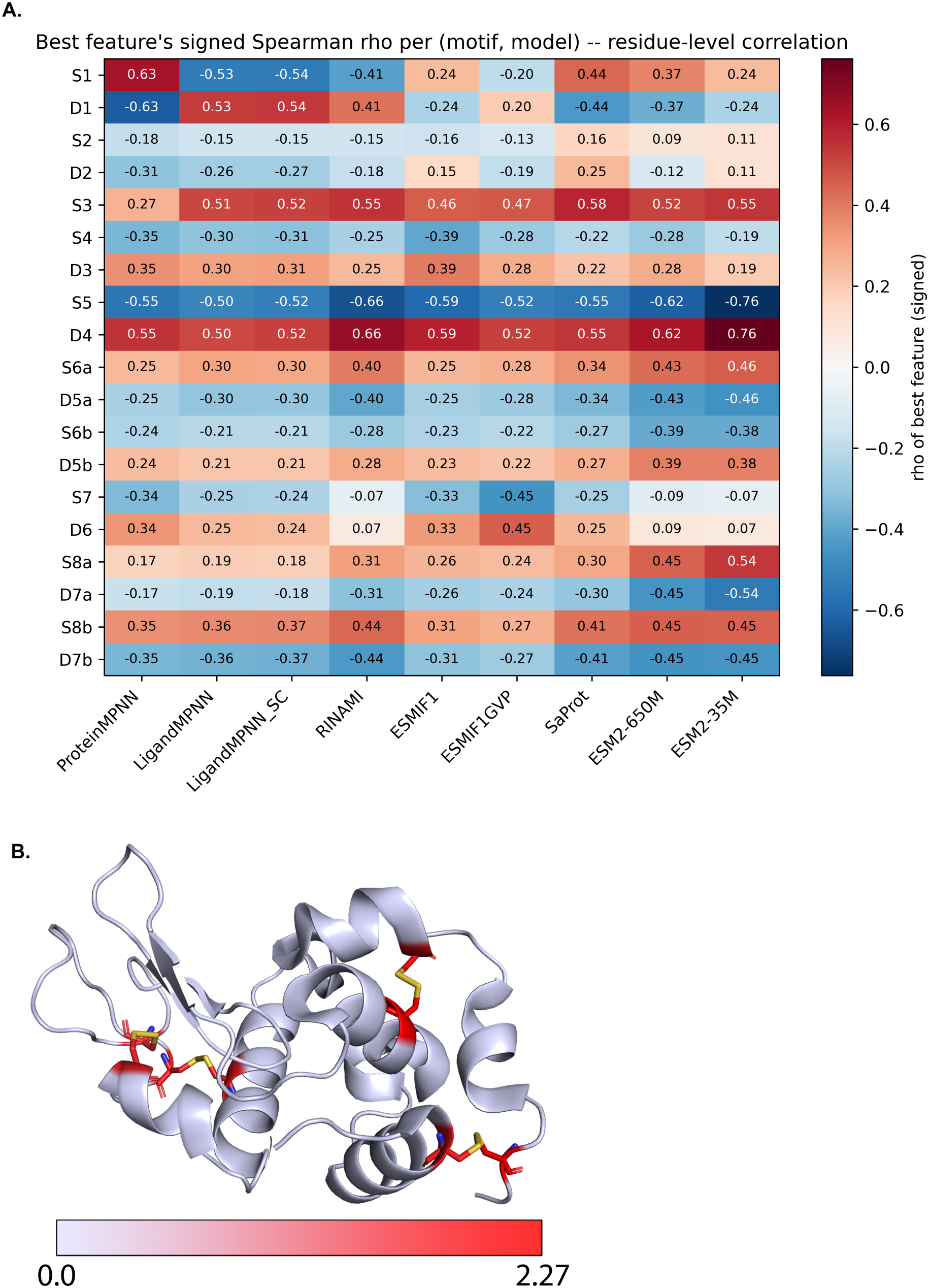
Feature correlation dictionary. **A.** Heatmap of SAE features and their top Spearman’s ρ correlation with stabilizing and destabilizing structural motifs. Coloured by correlation strength. Red correlations are positive, blue correlations are negative. **B.** Protein (PDB_ID: 4GN5) (Steemson *et al*., 2014), coloured by SaProt f2068 activation, which identifies disulfide bridges within the protein structure. Disulfides are coloured by activation value and displayed as sticks.

### The sparse feature dictionary finds known starting residues for thermostability optimization by only training on protein embeddings

The SAE dictionary finds experimentally validated starting points for thermostability optimization. This was achieved by only training SAEs on protein embeddings. The dictionary was tested against a GB1 chemical-denaturation dataset (site-saturation mutagenesis at every position) and a CD4 D1-D2 melting temperature (T_m_), dataset (rationally designed mutations). On GB1, the SAE achieves 65% overall accuracy for starting-point identification, below RINAMI (70%) and above ThermoMPNN (54%) and a random baseline (50%). This gap is stratum-dependent: At stabilizing positions, SAE accuracy is 76% (tied with RINAMI, below ThermoMPNN’s 100%, above random’s 50%); At destabilizing positions, SAE accuracy is 55% (vs. RINAMI’s 65%, ThermoMPNN’s 15% and random’s 50%). False positive rates (how often a model predicts a destabilizing position as stabilizing), are 40% for RINAMI, 50% for the SAE, 90% for ThermoMPNN and 50% for the random baseline. The SAE therefore performs best at identifying stabilizing rather than destabilizing residues. It is worth mentioning that both RINAMI and ThermoMPNN were trained on labelled GB1 protease susceptibility data, and so have inflated numbers at identifying stabilizing and destabilizing positions within GB1. In the CD4 D1-D2 dataset, representative hits within the SAE dictionary include A55 (Figure 4a) and I24. A55 was found by ProteinMPNN f849, which captures hydrophobic core packing. Standalone A55V increases the T_m_ by 8°C. I24 was found by ESM2-35M f561 (Figure 4b) and ESM2-650M f2502 (Figure 4c), which identify high ß-strand propensity. Standalone I24T increases the T_m_ by 10.5°C. The SAE also finds an epistatic quadruple. G6 (Figure 4d) is found by ESM2-35M f751 (which captures destabilizing loop glycines), A55 and V128 are found by ProteinMPNN f849 and V168 (Figure 4e) is found by ESM-IF1-GVP f848 (which finds residues with high mean contact separation). Together, G6A, A55V, V128L and V168L raise the T_m_ by 26°C. The SAE dictionary can therefore serve as a starting point for mutagenesis-guided thermostability optimization.

**Figure 4.**
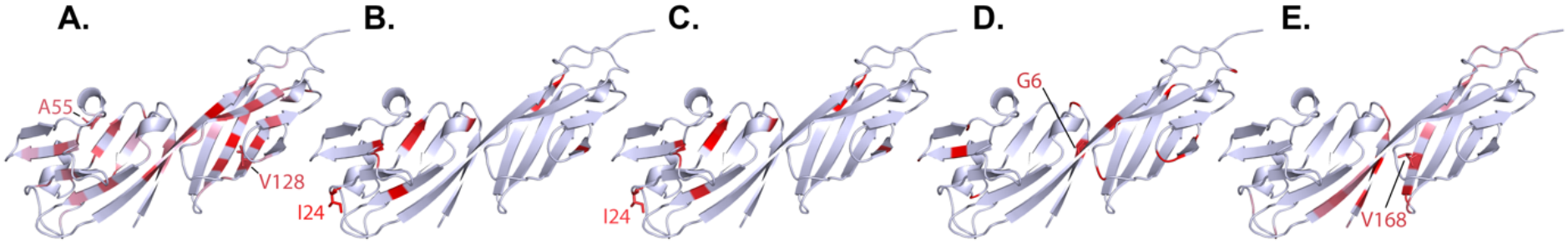
Identified thermostabilizing residues in CD4 D1-D2. **A.** CD4 D1-D2 (PDB_ID: 1GC1), coloured by ProteinMPNN f849 activation, which detects the hydrophobic core of the protein. A55 is labelled in pink, V128 is labelled in red. Both are displayed as sticks. **B.** CD4 D1-D2, coloured by ESM2 35M f561 activation, which detects high strand propensity residues. I24 is labelled in red and displayed as sticks. **C.** CD4 D1-D2, coloured by ESM2 650M f2502 activation, which detects the high strand propensity residues. I24 is labelled in red and displayed as sticks. **D.** CD4 D1-D2, coloured by ESM2 35M f751, which detects destabilizing glycines in loops. G6 is labelled in red and displayed as sticks. **E.** CD4 D1-D2, coloured by ESM2-IF1 GVP f848, which detects residues with high contact separations. V168 is labelled in red and displayed as sticks.

## Discussion

The SAE dictionary deployed here is more scalable, generalizable and faster than comparable state-of-the-art methods for finding starting points for thermostabilizing mutagenesis. First, by training only on natural sequence and structure embeddings, the SAE achieves identical performance to RINAMI at finding stabilizing residues in GB1. ThermoMPNN has higher performance at finding stabilizing residues, but also predicts 53/55 positions in GB1 as stabilizing, and so is not discriminative for this task. All models struggle to find destabilizing residues. The SAE likely struggles to identify destabilizing residues because it trains on natural sequence and structure embeddings, whose proteins are evolutionarily selected for baseline stability. As a result, stabilizing motifs are more common than destabilizing ones in the training data. Furthermore, the underlying foundation and design models were not trained to explicitly capture these rarer, destabilizing motifs. Their embeddings would not contain them as a result. Thus, it would be unlikely for the SAE to be able to learn them. This limitation is offset by the SAE’s scalability. While RINAMI and ThermoMPNN require labelled protease susceptibility data, the SAE only requires upstream protein embeddings and so scales easily to leverage massive sequence and structure databases to find destabilizing motifs. Secondly, the SAE dictionary is not contained to the subset of proteins within the protease-susceptibility dataset, and can be applied to any protein so long as it has both a sequence and structure available. Thirdly, SAE training is faster. SAE-training does not require a dedicated supervised training loop unlike RINAMI and ThermoMPNN. Instead, all training is unsupervised on the upstream embeddings. This method also does not rely on a time-consuming wet-lab data-collection step. In all, the SAE method described here represents a novel method that achieves competitive accuracy without training on labelled data.

The SAE dictionary mimics the global structure of thermostability within proteins. Many protein design models predict how a single mutation will affect the thermostability of a protein (Dahiyat and Mayo, 1997; Leaver-Fay *et al*., 2011; Mou *et al*., 2015). This is because thermostable proteins only engage a few more moderately stabilizing interactions than their mesostable homologues (Kumar, Tsai and Nussinov, 2001; Folch, Dehouck and Rooman, 2010; Miotto *et al*., 2019). However, these individually stabilizing interactions occur in concert throughout the protein’s structure to produce the intrinsic property of thermostability. The SAE, by training on embeddings that model these global protein relationships, captures this key component of thermostability. The high accuracy at identifying stabilizing residues throughout GB1’s structure reflects this. Targeting mutagenesis away from these residues during thermostability optimization preserves the protein’s evolvability, and improves the chance of optimization success. Furthermore, the SAE features can be used for downstream steering to optimize the property of thermostability (Boxó, Stocco and Ferruz, 2025). Therefore, the SAE dictionary assembled here is well aligned to the task of finding starting points for thermostability optimization.

Thermostability is an intrinsic property of proteins that derives from both sequence and structural components. Because the ML models assessed here were trained on large quantities of sequence, structure and paired sequence/structure data, they have learned to model the fundamental and shared properties across proteins that contribute to thermostability. This is independent of training objective. RINAMI was trained to output Δ*G* from a protein sequence/structure pair, and the ESM2 models and SaProt were trained to reconstruct sequences and sequence/structure tokens respectively. All three models have classification statistics above noise, indicating that the signal for thermostability is identifiable within the embeddings space. In ProteinMPNN’s embeddings, dimension 17 has a strong correlation with protein loop percentage, a known global-scale thermostability determinant (Ahmed *et al*., 2022). The SAE reveals that f606 contributes the largest increase in value to dimension 17 during SAE reconstruction (Supplementary Figure 3). F606 captures prolines (Figure 5a), across secondary structures (Figure 5b). Prolines contribute to thermostability by rigidifying the protein backbone, owing to a rigid φ = -60° torsion angle. Within ProteinMPNN’s embeddings, dimension 17 contains a global scale thermostability determinant, while also encoding residue-level thermostability determinants. The same thermostability determinants have been learned in other models too. ESM2 f651 captures prolines (Figure 5c) across secondary structures (Figure 5d). Model architecture-independent convergence on the same thermostability determinants indicates that the models have learned the same aspects of the intrinsic biophysical protein property of thermostability. Finding these shared, established thermostability determinants across models’ sparse features may also explain how models like ProteinMPNN or PLMs are able to generate stable proteins.

**Figure 5.**
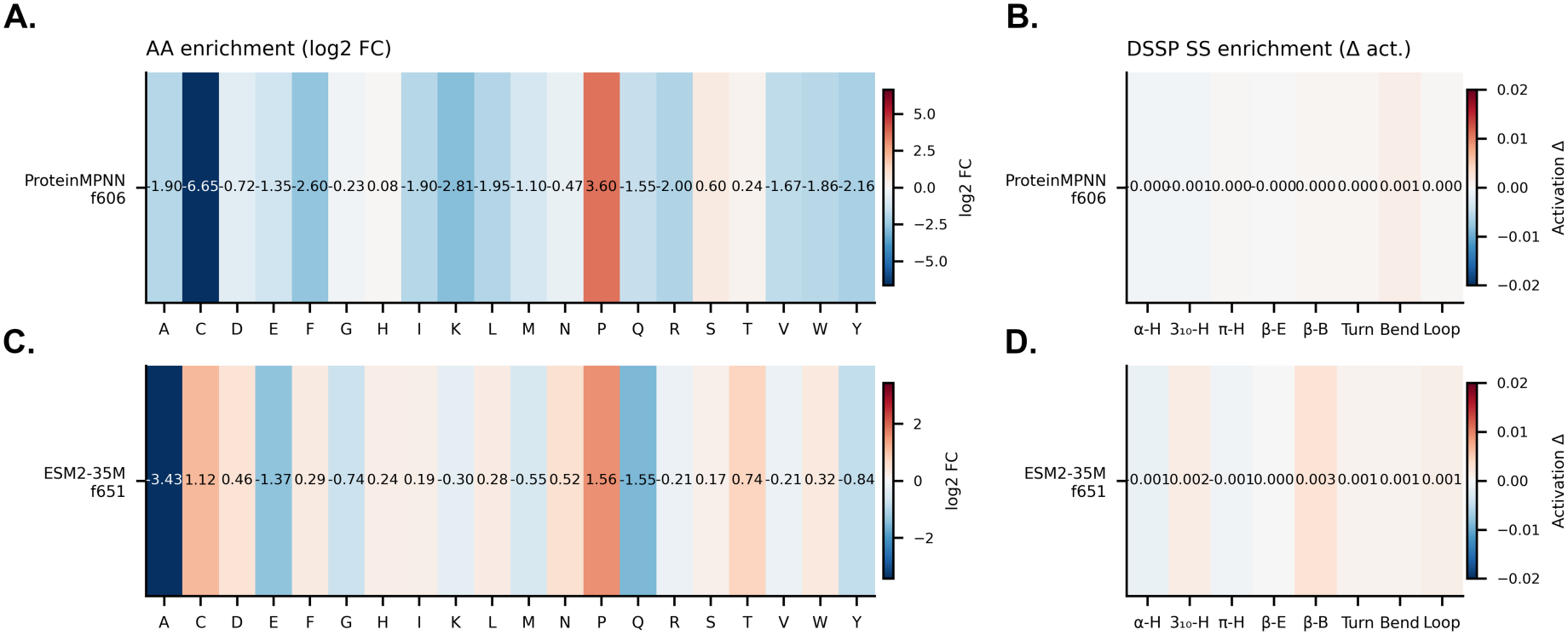
Proline backbone rigidification across models. **A.** Amino acid log_2_ fold-change feature activation heatmap for ProteinMPNN f606. **B.** ProteinMPNN f606 secondary structure feature enrichment heatmap. **C.** Amino acid log_2_ fold-change feature activation heatmap for ESM2 35M f651. **D.** ESM2 35M f651 secondary structure feature enrichment heatmap.

One intriguing hypothesis is that model architectures need to be aligned with the specific thermostability determinants they intend to capture. Structure-conditioned models successfully captured structurally destabilized motifs. ProteinMPNN f471 captures low helix propensity residues within helices. The destabilized structures produced by these low propensity measurements provide unique fingerprints for recognition by structural models. Similarly, PLMs were successful at finding stabilizing and destabilizing motifs dependent on individual residues and their residue context. For example, ESM2 35M f751 captured glycines in loops, turns and bends. These glycines have flexible torsion angles and so a unique structural fingerprint is elusive, but are often found in distinct sequence contexts (Chou and Fasman, 1977). Interestingly, within our results, closer analysis of ESM2 35M sparse features often reveals residue detectors (finding every amino acid of a particular identity), rather than distinct thermostabilizing motif detectors. Finally, sequence- and structure-conditioned models capture motifs with both distinct sequence and structural contexts. For example, cysteine disulfide and coordinate bonds both require cysteine residues with specific bond geometries, and SaProt f2068, and RINAMI f992 (Figure 6) have captured these motifs respectively. Therefore, model alignment to the goal of identifying stabilizing and destabilizing motifs during development may improve thermostability prediction in the next generation of protein foundation and design models.

**Figure 6.**
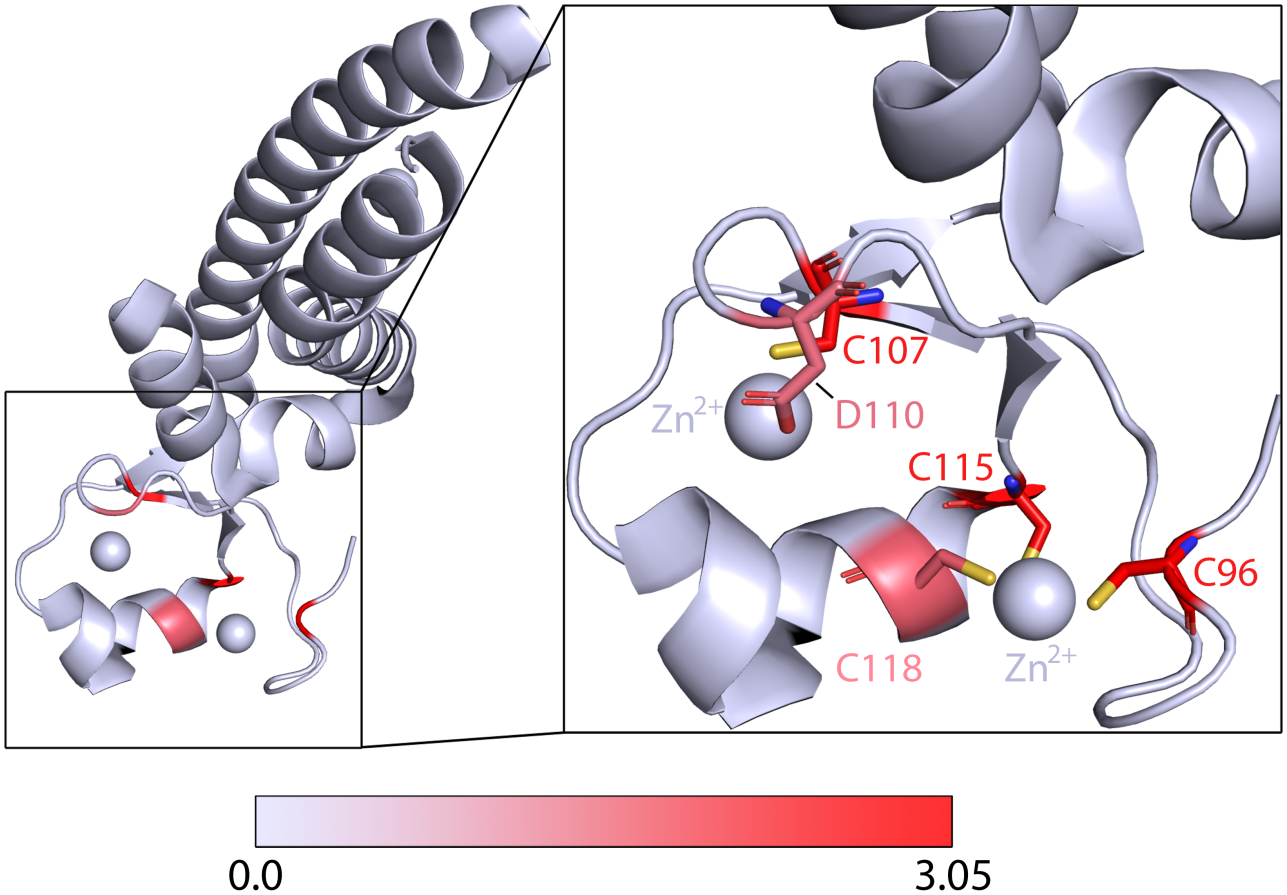
RINAMI f992 coordinating cysteines. Protein (PDB_ID: 5VA4) (Wagner *et al*., 2018), coloured by RINAMI f992 activation, which identifies coordinating cysteine residues within the protein structure. Firing residues are coloured by activation value and displayed as sticks.

There are significant limitations beyond the findings presented here, which are all active areas of research. First, ProteinMPNN performs poorly at thermophile adaptation classification. In spite of this, ProteinMPNN D17 has a strong correlation to loop percentage, known global thermostability determinant, and its SAE-derived sparse features identify known thermostability determinants such as helix-to-loop transitions in f2 and prolines in f606. It remains unclear why, despite containing known thermostability determinants, ProteinMPNN embeddings struggle at the classification task. One hypothesis is that the inverse folding training objective is poorly aligned to the task of thermostability prediction. Conditioning sequence-generation on structure loses sequence-based compositional signals that underpin thermostability and does not optimize for structural energetics. Training an SAE on a later ProteinMPNN decoder layer could re-introduce residue specificities and improve performance. In fact, when structural embeddings are combined with sequence embeddings and training to reconstruct Δ*G* (in RINAMI), performance improves markedly; Although it is unclear which of the two is responsible for most of the performance improvement. Secondly, our dataset of protein structures and their sequences have been used during training and validation of ProteinMPNN, LigandMPNN and RINAMI and are likely to have been used during training and validation of ESM2, ESM-IF1 and SaProt. The embeddings computed are consequently in part a lookup of what the model has already seen, and so the resulting embeddings are sharper than they would have been if the model has never seen them. This would inflate classification performance. Future work would entail assembling a larger, unseen structure-sequence dataset. Thirdly, a binary classification task was performed, in which proteins were labelled 1 or 0 depending on whether their organism of origin was a thermophile or a non-thermophile respectively. Going forward, the label should be the optimum growth temperature of the organism of origin, and the model should regress towards these optimum growth temperature values. Finally, SAE training performance differences between models affect the downstream interpretability of resulting features. The best hyperparameters for the SAE trained on ESM2 650M embeddings remained overfit. This is because the embeddings produced by ESM2 650M are information dense and there are limited per-residue embeddings in the training data used here. Previous studies have used orders of magnitude more protein sequences than were used in this study (5 million sequences in Simon and Zou, and 50 million in Gujral et al.,). Consequently, the SAE may have struggled to increase the sparsity of concepts within this high parameter model’s embeddings and hence not produced interpretable features.

### Conclusion

In conclusion, the machine learning models tested have learned hierarchical determinants of thermostability through training objectives other than protein thermostability prediction. The models compress these thermostability determinants dimensions that can be interpreted using SAEs. Through mechanistic interpretation of the per-protein and the per-residue embeddings, individual amino acid, secondary structure and global fold determinants of thermostability have been identified across all models. These determinants produced a dictionary that successfully found many of the residues that, when mutated experimentally, improved the thermostability of several proteins, including one with therapeutic relevance. This was achieved by training solely on protein embeddings rather than on labelled stability information. Collectively these features provide a basis for further model development and for generative steering to enrich for thermostable protein generation, a significant objective of protein design.

## Supplementary Tables and Figures

**Supplementary Table 1.**
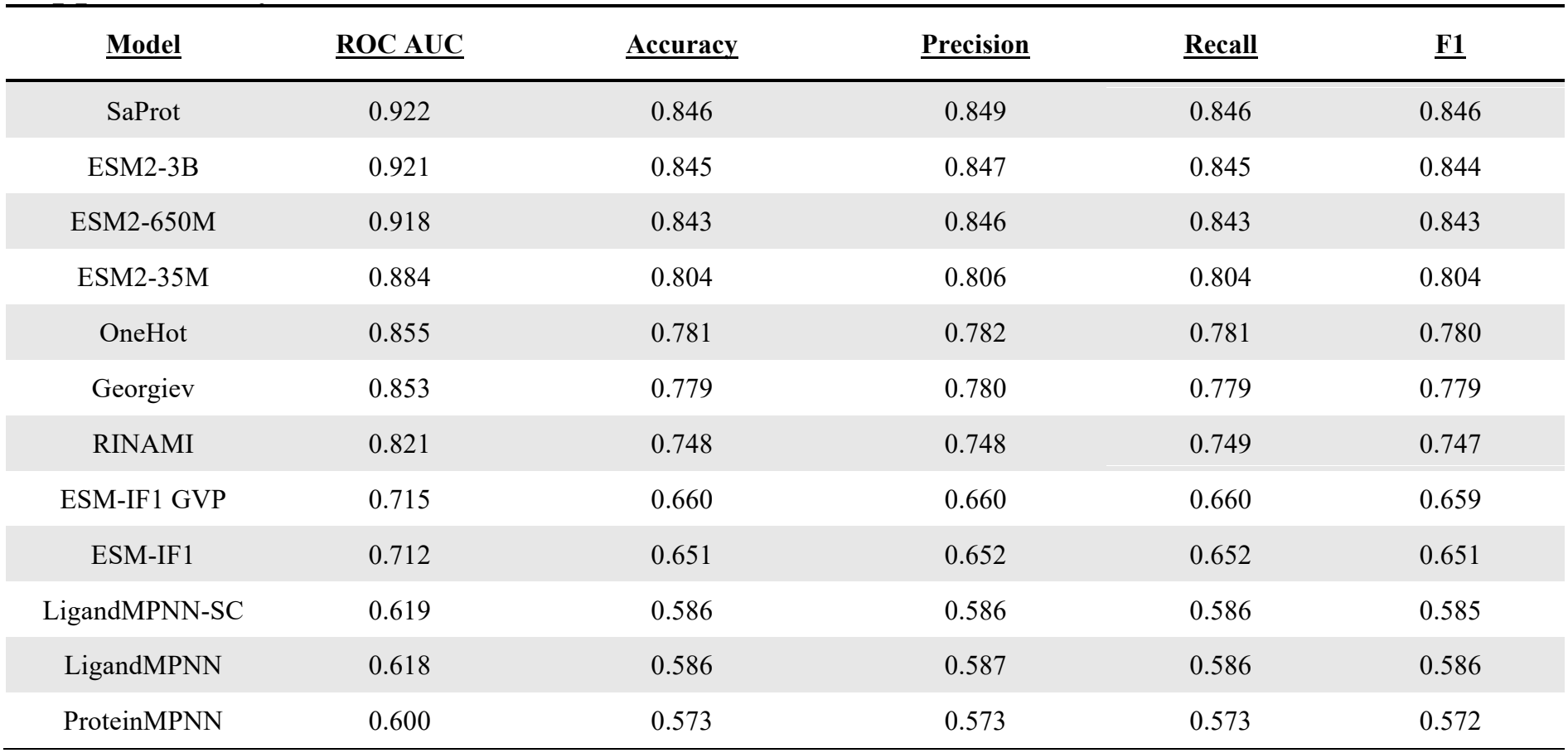
Mean classification statistics across classifiers.

| **Model** | **ROC AUC** | **Accuracy** | **Precision** | **Recall** | **F1** |
|---|---|---|---|---|---|
| SaProt | 0.922 | 0.846 | 0.849 | 0.846 | 0.846 |
| ESM2-3B | 0.921 | 0.845 | 0.847 | 0.845 | 0.844 |
| ESM2-650M | 0.918 | 0.843 | 0.846 | 0.843 | 0.843 |
| ESM2-35M | 0.884 | 0.804 | 0.806 | 0.804 | 0.804 |
| OneHot | 0.855 | 0.781 | 0.782 | 0.781 | 0.780 |
| Georgiev | 0.853 | 0.779 | 0.780 | 0.779 | 0.779 |
| RINAMI | 0.821 | 0.748 | 0.748 | 0.749 | 0.747 |
| ESM-IF1 GVP | 0.715 | 0.660 | 0.660 | 0.660 | 0.659 |
| ESM-IF1 | 0.712 | 0.651 | 0.652 | 0.652 | 0.651 |
| LigandMPNN-SC | 0.619 | 0.586 | 0.586 | 0.586 | 0.585 |
| LigandMPNN | 0.618 | 0.586 | 0.587 | 0.586 | 0.586 |
| ProteinMPNN | 0.600 | 0.573 | 0.573 | 0.573 | 0.572 |

**Supplementary Figure 1.**
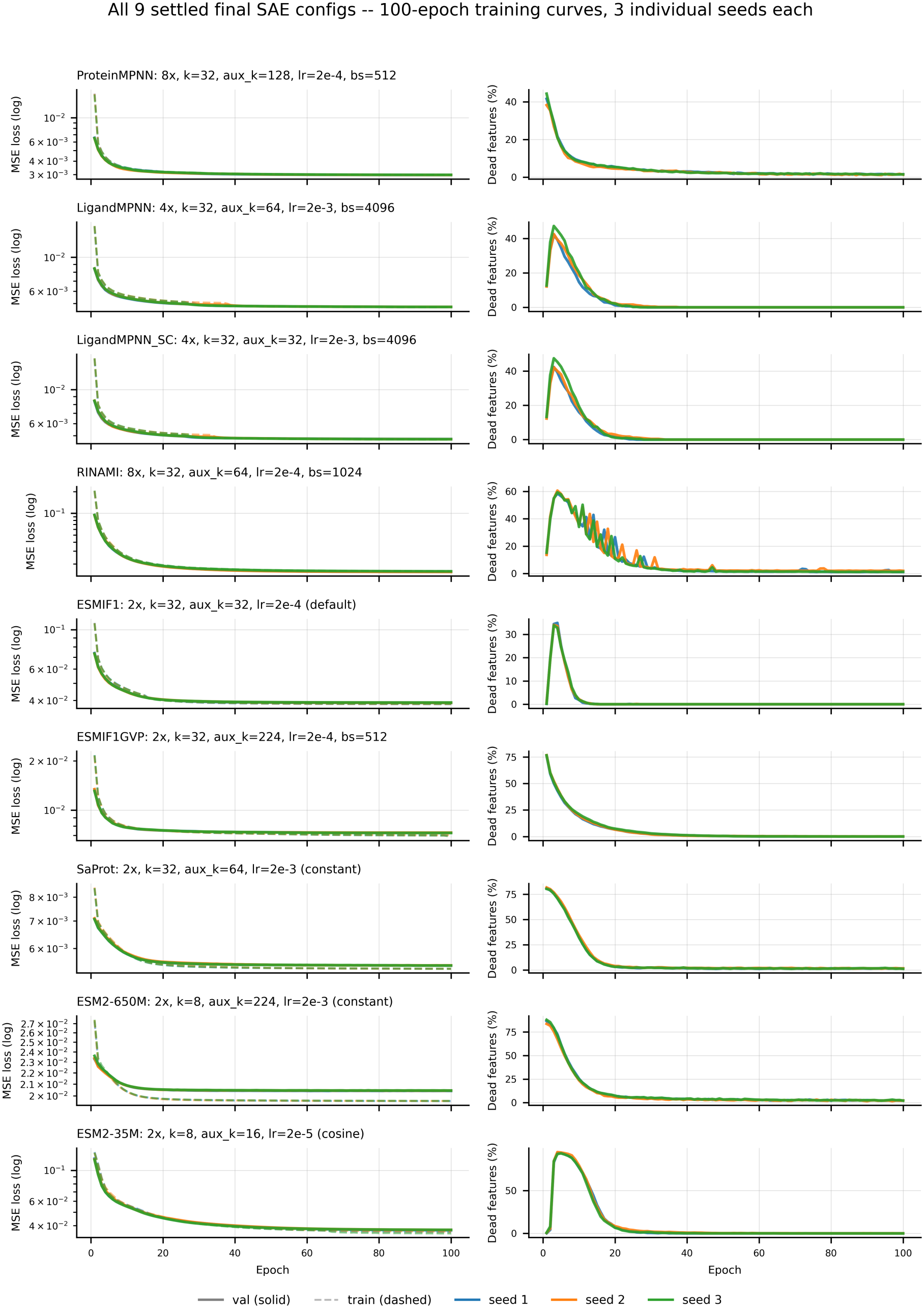
SAE training curves for best models. The model whose embeddings were used for training are listed, as are the hyperparameters for the model in question. MSE loss per epoch is displayed in the left hand column. Dead feature percentage per epoch is displayed in the right column. Validation curves are solid lines, training curves are dashed lines. Owing to a known seed-dependence of training performance in TopK SAEs, 3 seeds were randomly initialised for training in blue (seed 1), orange (seed 2) and green (seed 3).

**Supplementary Figure 2.**
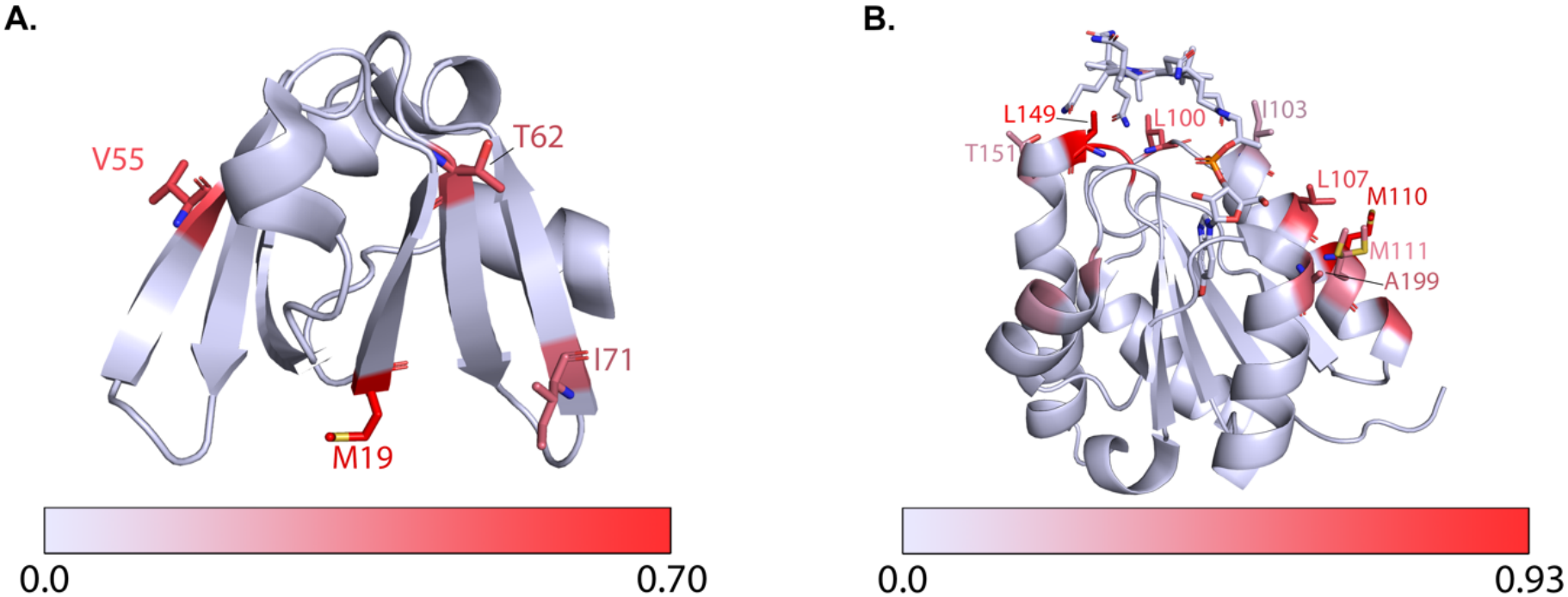
Rubric-identified exposed hydrophobics. **A.** Protein (PDB_ID: 1TSF) (Sidote, Heideker and Hoffman, 2004), coloured by RINAMI f945 activation, which identifies exposed hydrophobics within the protein structure. Exposed hydrophobic residues are coloured by activation value and displayed as sticks. **B.** Protein (PDB_ID: 1Y80), coloured by SaProt f616 activation, which identifies exposed hydrophobics within the protein structure. Exposed hydrophobic residues are coloured by activation value and displayed as sticks. The CO-5-methoxybenzimidazolylcobamide cofactors is displayed as sticks.

**Supplementary Figure 3.**
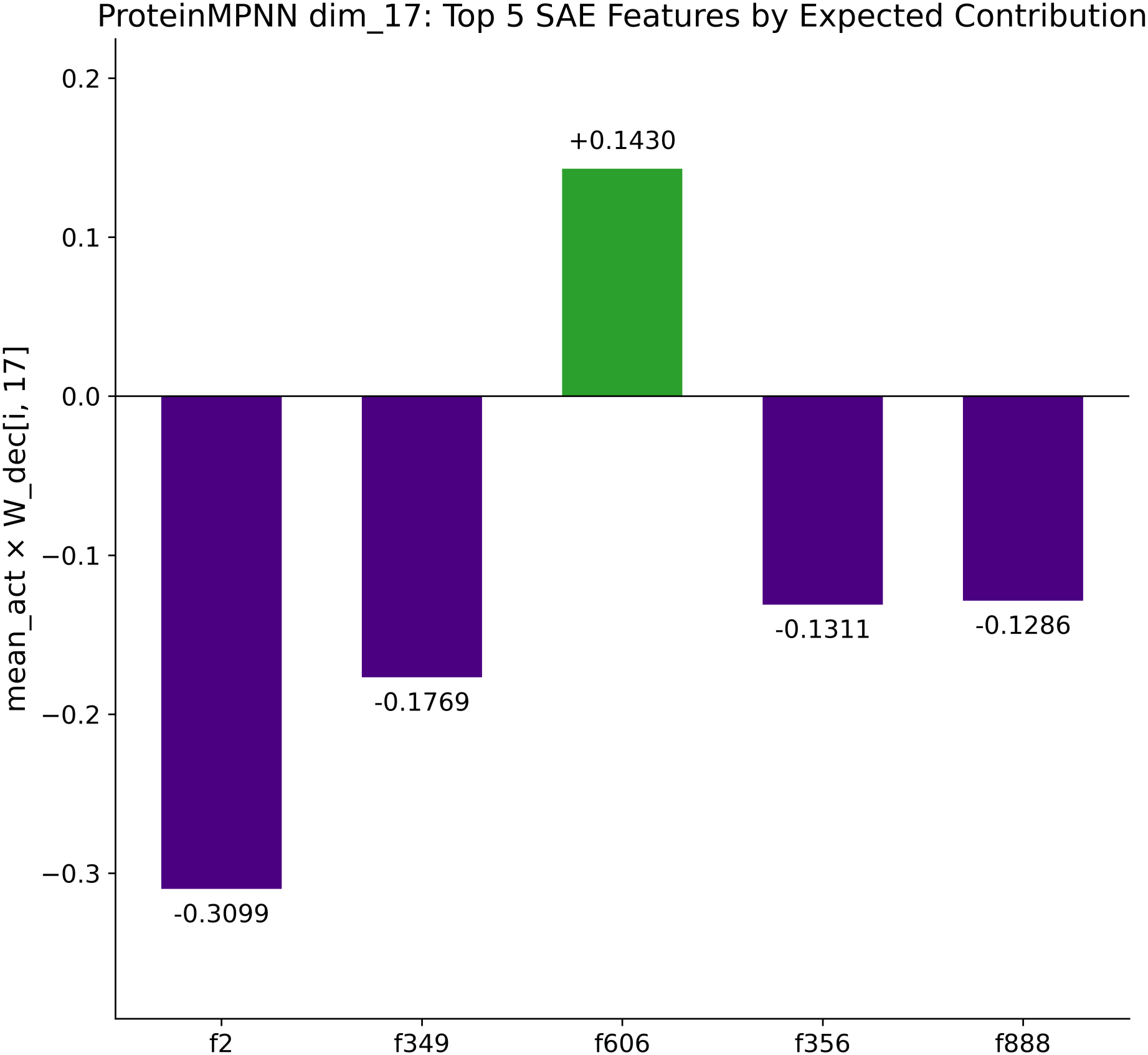
Expected contribution to D17 reconstruction. Graph showing expected contribution of the top 5 features identified by the SAE to ProteinMPNN D17, along with whether it increases (green) or decreases (purple) mean D17 value. This was computed on test set proteins.

